# Cyanine Dye Structure Governs In Vivo Circulation and Collagen Targeting of Collagen Hybridizing Peptides

**DOI:** 10.64898/2026.12.18.775344

**Authors:** Tian Morrison, Aidan Bender, Francesca Tonelli, Antonella Forlino, S. Michael Yu

## Abstract

**Rationale:** Collagen hybridizing peptides (CHPs) labeled with near-infrared fluorescent (NIRF) dyes are promising diagnostic and therapeutic tools due to their ability to bind specifically to denatured collagen. Previous studies suggested that the attached dye influences the duration of CHP signal *in vivo*, yet the structural basis for this effect remains unclear. Here, we investigated how the structures of two widely-used cyanine dyes, Cy5 and sulfonated-Cy7.5 (sCy7.5), affect the *in vivo* behavior of their CHP conjugates, with the goal of establishing design principles for future CHP-based diagnostics and therapeutics.

**Methods:** We synthesized (GfO)_9_ CHPs and scrambled-sequence controls bearing Cy5 or sCy7.5 and characterized their triple helical folding by circular dichroism spectroscopy. We tested the NIRF-CHPs and the free dyes for binding independently to denatured collagen and to bovine serum albumin (BSA) as a model serum protein. Clearance and biodistribution in healthy mice were compared by NIRF imaging and PET/MR, using NIRF-CHPs additionally labeled with ^64^Cu-NOTA. Targeting of denatured collagen was evaluated in the Chihuahua (Chi/+) zebrafish model of osteogenesis imperfecta (OI).

**Results:** The dye conjugation did not compromise CHPs’ capacity to fold into triple helices. Although Cy5-CHPs specifically bound to denatured collagen, free sCy7.5 and scrambled sCy7.5-CHPs showed considerable nonspecific binding to denatured collagen. sCy7.5 and its CHP conjugates bound to BSA with 1.8- to 2.9-fold higher association constants (k_a_) than the corresponding Cy5 compounds. In healthy mice, Cy5-CHPs cleared within 6 hr after intravenous injection, whereas sCy7.5-CHPs were still detectable in blood and tissues after 72 hr. PET/MR imaging independently confirmed the slower clearance of sCy7.5-CHPs. In the vertebrae of OI zebrafish, targeted Cy5-CHPs showed significantly higher signal than scrambled controls, while sCy7.5-CHPs showed similar signal due to nonspecific uptake.

**Conclusions:** Our results indicate that the extended aromatic surface of naphtho-fused dyes, such as sCy7.5 and Cy5.5, drives nonspecific binding to serum proteins, leading to delayed renal clearance, prolonged circulation, and reduced collagen-targeting of their CHP conjugates. In contrast, Cy5, which has smaller benzo-fused rings, exhibits lower affinity for albumin, and its CHP conjugates clear rapidly, while allowing specific collagen targeting. NIRF-CHPs bearing rapidly-cleared dyes (Cy5) are therefore better-suited for diagnostic imaging, whereas albumin-binding dyes (sCy7.5, Cy5.5) may be useful for prolonging CHP exposure in drug delivery.

## Introduction

Collagen is the most abundant protein found in mammals, constituting a significant portion of the extracellular matrix (ECM) [1]. Its functions extend beyond structural support, as collagen can dynamically influence cell proliferation, migration and differentiation [1, 2]. In healthy tissue, collagen remodeling (synthesis and degradation) is carefully orchestrated to maintain homeostasis; however, it can become dysregulated in pathological states.

At the molecular level, collagen possesses a characteristic triple helical structure, comprised of three left-handed polyproline II-type strands [2], which can unfold at body temperature to enable remodeling [3, 4]. To fold into a stable triple helix, it is essential that glycine (G) is every third amino acid, resulting in repeated GXY motifs, where X and Y are commonly proline (P) and hydroxyproline (O) [1, 2]. GPO repeats and other sequences common to collagen have been widely used to design collagen mimetic peptides (CMPs) for studying the triple helical folding behavior of collagen [5]. CMPs based on GPO repeats exhibit high triple helical propensity, and our lab has shown that such CMPs in single-stranded form, newly-termed collagen hybridizing peptides (CHPs), can bind specifically to denatured collagen by forming a triple helical structure with the denatured collagen strands. Collagen denaturation can arise from proteolytic cleavage related to disease or from mechanical damage following injury [5–8]. CHPs labeled with various imaging agents, such as fluorophores and radioisotopes, have been used to detect *in vivo* collagen remodeling activity in models of cancer [9–11], arthritis [12, 13], and fibrosis [14–17]. More than 20 peer-reviewed studies have used CHPs to target collagen damage in pathology and injury, making them a rapidly growing tool for specifically visualizing collagen damage across a wide range of diseases.

Fluorescence imaging of live animals is a powerful preclinical tool for disease detection and treatment monitoring due to its high-sensitivity, relatively low cost, and noninvasive nature [18]. Indocyanine green, a near-infrared fluorescent (NIRF) dye, is used clinically for retinal angiography and to guide solid tumor resection [18, 19]. Because NIRF dyes absorb and emit around 650 to 900 nm, where there is minimal overlap with the absorption spectra of hemoglobin, lipids, and water, they can achieve tissue penetration up to a few cm [18–20], with little autofluorescence from tissues. Therefore, NIRF dyes are an attractive option for real-time imaging of small animals during the development of novel theranostic molecules.

Many CHPs developed for *in vivo* imaging were conjugated with NIRF dyes, typically cyanine derivatives, such as IR680RD and IR800CW [6, 9, 21, 22]. Cyanine dyes (Fig. 1), which have been widely studied, possess two nitrogen atoms bearing aromatic heterocycles, which are connected by a conjugated chain with an odd number of carbon atoms [23–25]. This conjugation allows for delocalization of electrons, conferring resonance structures and the high near-infrared fluorescence intensity associated with cyanine dyes [23, 24]. Absorption and emission maxima can be tuned by varying the length of the polymethine chain, where a greater number of carbon atoms leads to longer wavelengths [25]. Overall, the versatility, photostability, and high fluorescence efficiency of cyanine dyes has made them popular choices for labeling biological molecules for live animal imaging.

**Fig. 1.**
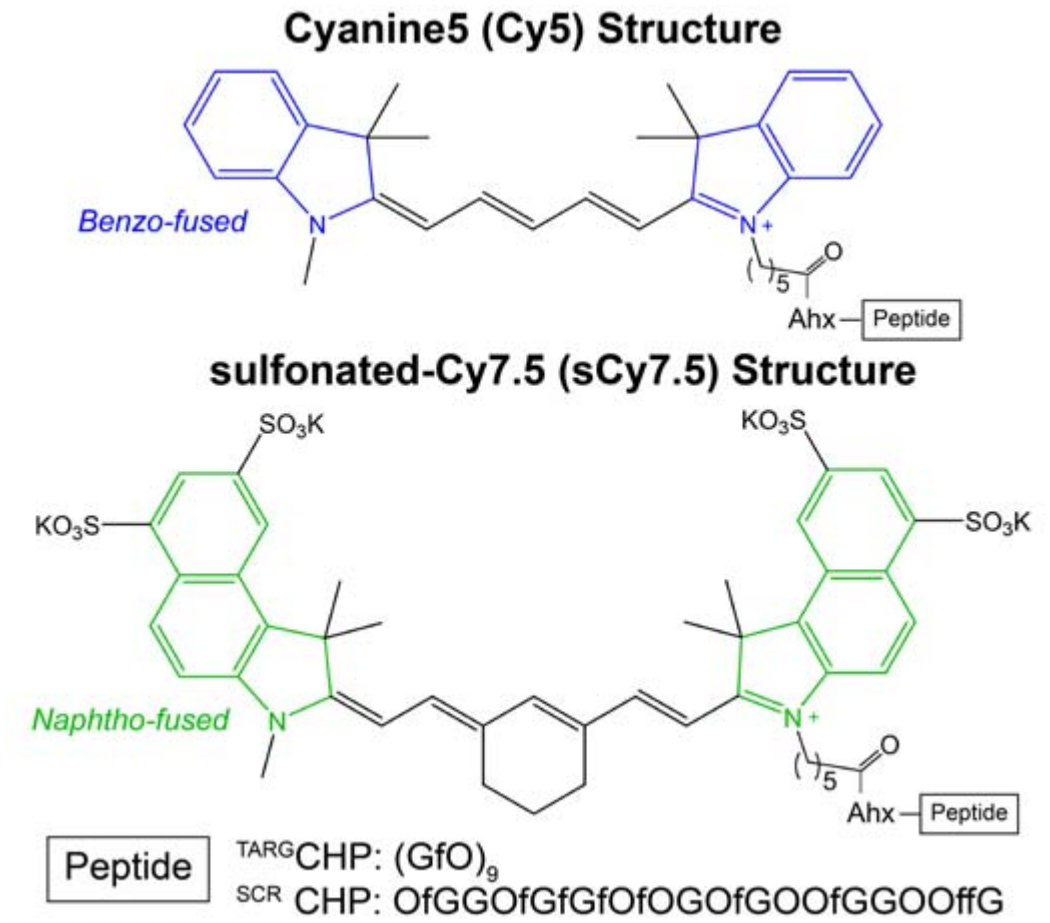
Chemical structures of Cy5 and sCy7.5 conjugated to the targeted or scrambled CHPs with Ahx linker (Ahx: aminohexanoic acid; f: (2S, 4S)-4-fluoroproline; O: 4-hydroxyproline). Dye nomenclature: in (s)CyX.(5), “s” means the dye is sulfonated; “X” is the number of methine carbons linking the two heterocycles (5 or 7); and “.5” indicates that the terminal rings are naphtho-fused rather than benzo-fused.

Compared to the wealth of knowledge on how molecular structure affects the optical and chemical properties of cyanine dyes, there is limited understanding of how their structures influence the properties of the molecule they label, for example, the pharmacokinetics (PK) and biodistribution (BD) of cyanine-conjugated probes *in vivo*. This concern is reduced when the dye contributes only a small fraction of the conjugate’s overall molecular weight, as is the case with fluorophore-labeled antibodies. However, when labeling small molecules such as CHPs, a NIRF dye can drastically alter their *in vivo* behavior. Several reports have demonstrated that aromaticity and hydrophobicity of cyanine dyes can influence their binding affinity to serum proteins [26–30]. Studies have shown that increased hydrophobicity generally increases a dye’s affinity for albumin [28, 29]. Interestingly, aromatic groups within the dyes may also influence albumin affinity, although the mechanism remains unknown [26]. Overall, these findings have significant implications for dye choice during design of novel peptide probes, especially CHPs.

The effect of dye structure on the PK/BD of the dye-labeled molecule has implications beyond *in vivo* imaging, since it can directly influence bioavailability – a key determinant of drug delivery and therapeutic efficacy. *In vivo* circulation time of small molecules and peptides can be prolonged by modifying them with a moiety that binds nonspecifically to serum proteins, such as albumin [31–33]. Furthermore, albumin is known to bind a wide variety of hydrophobic endogenous and exogenous ligands [34]. Given the reported affinity of cyanine dyes for albumin, dye choice becomes an important consideration depending on the intended CHP application. Exploiting serum albumin binding to extend CHP half-life could be desirable for drug delivery, as demonstrated with GLP-1 analogs [35], whereas for diagnostic applications, rapid clearance is preferable and this same effect would be undesirable.

In this study, we investigated how dye conjugation – using either Cyanine5 (Cy5) or sulfonated-Cyanine7.5 (sCy7.5) – affects CHPs’ albumin binding and *in vivo* clearance. These two dyes were selected because they are widely used for *in vivo* imaging but differ in hydrophobicity and size of aromatic group, properties likely to influence nonspecific binding and circulation times. Cy5 is more hydrophobic, whereas sCy7.5 carries a larger fused aromatic ring system. By combining independent *in vitro* binding assays to denatured collagen and to bovine serum albumin (BSA) and *in vivo* imaging modalities (fluorescence and PET/MR) in mice and zebrafish, we show that this seemingly minor labeling choice substantially alters CHP circulation time. These findings point to dye selection as an important, and often overlooked, design parameter for CHPs, suggesting that albumin-binding moieties, more broadly, could be used to tune CHP circulation for diagnostic or therapeutic applications.

## Materials and Methods

### Synthesis of cyanine-conjugated collagen hybridizing peptide (CHP)

Reagents were purchased from Sigma Aldrich unless otherwise specified. NHS ester cyanine dyes (Cy5 and sCy7.5) were purchased from Lumiprobe (Westminster, USA) and sCy7.5-CHPs (targeted and scrambled sequences) were purchased from 3Helix (Salt Lake City, USA). 1,4,7-triazacyclononane-N,N’,N’’-triacetic acid (NOTA) NHS ester was purchased from CheMatech MDT (Dijon, France). All acids for radiometal production were purchased from Thermofisher at trace metal grade (>99.999%).

CHPs were synthesized on a Rink-Amide MBHA resin (Aapptec, Louisville, USA) with standard Fmoc-chemistry using a Focus XC auto-synthesizer (Aapptec, Louisville, USA). Fmoc-protected Gly (G), Hyp(tBu) (O), *cis*-4-fluoro-Pro (f, Chem-Impex, Wood Dale, USA) and aminohexanoic acid (Ahx) were used to synthesize targeted and scrambled peptide sequences with Ahx at the N-terminus. HBTU and 1-hydroxy-7-azabenzo-triazole (HOAt, Aapptec) were used as coupling reagents. Four molar equivalents of amino acid and coupling reagents were premixed and added to the resin, along with six molar equivalents of diisopropylethylamine, and allowed to react for a minimum of 90 min. N-terminal Fmoc groups were removed using 20% v/v piperidine in dimethylformamide.

To cleave peptides, resins were treated with a standard mixture of trifluoroacetic acid (TFA), triisopropylsilane (TIS), and DI water (95:2.5:2.5) for at least 3 hr. Crude peptides were precipitated by adding an excess amount of cold diethyl ether to the cleavage cocktail. Peptides were purified by reverse-phase high-performance liquid chromatography (RP-HPLC) on an Agilent Zorbax SB C-18 column.

NHS ester cyanine dyes (Cy5 or sCy7.5) were conjugated to the N-terminal amines of purified CHPs. In short, excess CHP in PBS (10 mg, 900 µL) was mixed with Cy5 in DMSO (2 mg, 100 µL) and stirred at 4 °C overnight in the dark. The mixture was purified with RP-HPLC, and electrospray ionization mass spectrometry (ESI-MS) was used to confirm the molecular weights of the dye-conjugated CHPs.

### Circular dichroism (CD) spectroscopy

Solutions of dye-labeled CHPs (150 µM) in 1×PBS (pH 7.4) were heated in a 60 °C water bath for 5 min and stored at 4 °C overnight to ensure CHPs were fully folded. CD experiments were performed using quartz cuvettes with 1 mm pathlengths and a JASCO J-1500 CD spectrophotometer. Data were processed with the JASCO Spectra Manager Version 2 software (Version 2.15.01).

Thermal melting curves were recorded in triplicate by monitoring ellipticity at 225 nm from 4 °C to 90 °C with a heating rate of 0.5 °C/min. Mean residue ellipticity (MRE, [θ]) was calculated using the equation: [θ] = (θ × *m*)/(*c* × *l* × *n*), where θ is the measured ellipticity (mdeg), *m* is molecular weight (g/mol), *c* is concentration (mg/mL), *l* is cuvette pathlength (mm), and *n* is the number of amino acid residues. Melting temperature (*T_m_*) was determined from the minimum of the first derivate of the melting curve.

To generate refolding curves, CHP solutions (250 µL) were heated in a 60 °C water bath for at least 5 min and quickly pipetted into CD cuvettes to minimize refolding. CD signal at 225 nm was subsequently recorded at 4 °C for 120 min, taking measurements every 20 sec. The percent folded was calculated using the following equation: % Folded = 100 × ([θ]*_t_* – [θ]_unfolded_)/([θ]_folded_ – [θ]_unfolded_), where [θ]_t_ is the MRE at time *t*, [θ]_unfolded_ is the MRE value at *t* = 0 min, and [θ]_folded_ is the MRE value of fully folded CHPs at 4 °C.

### Gelatin binding assays

Thin-film gelatin-coated plates were prepared as previously described [6, 9]. Briefly, 50 µL of gelatin from porcine skin was dissolved in PBS (10% w/v) at 80 °C and pipetted into wells of a 96-well clear flat-bottom plate (Corning, Corning, USA). The excess solution was pipetted out to leave a thin liquid film. After incubation at 4 °C for 15 min, the gelatin films were crosslinked by adding 100 µL of MES-buffered solution (pH 4.7) containing NHS (2 mM) and EDC (10 mM) to each well, followed by 2 hr incubation at room temperature. Wells were rinsed three times with PBS (100 µL/well) prior to CHP addition. All CHP and dye solutions were prepared at 10 µM in PBS. Targeted NIRF-CHPs were heated in a water bath at 60 °C for at least 5 min and quenched quickly to room temperature on ice before adding 50 µL to each well (n = 3). Scrambled NIRF-CHPs and free dye (50 µL) were added directly to each well (n = 3). Microtiter plates were covered from light and incubated at 4 °C overnight, followed by washing with PBS at room temperature three times each for 5 min. Fluorescence was measured on a SpectraMax M-2 microplate reader (Cy5 ex/em: 646/662 nm; sCy7.5 ex/em: 778/797 nm). All gelatin binding experiments were run in triplicate.

### Bovine serum albumin (BSA) binding assays

Determination of BSA association constants was based on a previously reported method [26]. Briefly, 2 mL of 2 µM BSA in PBS was added to a 1 cm pathlength cuvette and fluorescence of tryptophan residues was recorded (Ex/Em: 279/345 nm). Concentrated solution of free dye or NIRF-CHP (scrambled or targeted) was added to the BSA solution to increase the dye concentration by 0.5 µM and allowed to equilibrate for 2 min before recording fluorescence. This was repeated for a final dye concentration of 5 µM. Titrations using free dye and scrambled CHPs were performed at room temperature (∼20 °C). Binding experiments for targeted CHPs were performed at 37 °C to prevent CHP self-trimerization, which may interfere with BSA binding.

Relative fluorescence (RF) was calculated using the equation: RF = (F_0_ – F)/F, where F_0_ is the fluorescence of 2 µM BSA and F is the fluorescence at a given dye concentration. BSA association constants (k_a_) were determined from the slope of the linear best-fit line after plotting the data as concentration (M) vs. RF. Assays were performed in triplicate for all compounds.

### Near-infrared fluorescence (NIRF) imaging

Animal experiments involving mice were approved by the University of Utah’s Institutional Animal Care and Use Committee. Healthy NU/J mice (5 to 6 weeks old) were injected with 2 nmol (100 µL) of a sterile PBS solution containing either Cy5-^TARG^CHP, Cy5-^SCR^CHP, sCy7.5-^TARG^CHP, or sCy7.5-^SCR^CHP (Fig. 1). Mice were imaged using an IVIS Spectrum (PerkinElmer) instrument before CHP injection and at *t* = 2, 4, 6, 24, 48, and 72 hr post-injection (p.i.). The excitation/emission wavelength pair used for Cy5 was 640/680 nm and 740/800 nm for sCy7.5. Living Image software (PerkinElmer) was used to set image thresholds, draw regions of interest (ROIs), and quantify radiant efficiency from *in vivo* and *ex vivo* images. Following the final timepoint, mice were euthanized and organs were collected (heart, lung, kidneys, liver, stomach and intestines, and spleen) for *ex vivo* imaging (one per CHP group). *Ex vivo* blood samples were also collected from the heart and allowed to coagulate at room temperature for at least 30 min before centrifuging at 10,000 rpm for 15 min. Samples were kept frozen until analysis.

Mutant *Chi/+* osteogenesis imperfecta (OI) zebrafish were housed in centralized animal facility at the University of Pavia and NIRF imaging experiments were performed as previously described [36]. In short, adult fish were anesthetized prior to intraperitoneal injection of targeted or scrambled NIRF-CHPs (0.07 nmol) in PBS (5 µL final volume). At 24 or 72 hr p.i., zebrafish were euthanized, and their vertebral columns were collected and imaged using the Lumina IVIS Series III Spectrum imager (PerkinElmer). Living Image software was used to apply the same intensity scale, draw ROIs for each tissue, and quantify radiant efficiency.

### Cyclotron Production of ^64^Cu

^64^Cu was produced in the medical cyclotron facility at the Huntsman Cancer Institute at the University of Utah. ^64^Ni targets were electroplated to gold disks and irradiated at 60 µA for 180 min using a GE PETTRACE 800 series cyclotron with a GE solid target platform. ^64^Ni and the produced ^64^Cu were dissolved in 6 M HCl and separated using AG1-X8 resin, where ^64^Ni was eluted in 6 M HCl and captured for recycling, while ^64^Cu was eluted in 0.1 M HCl followed by neutralization to pH 6 with 1 M ammonium acetate solution. The purification of ^64^Cu was performed as a wholly automated process on a GE FASTLab 2 synthesizer.

### Radiolabeling of NOTA-CHP with ^64^Cu

CHPs were conjugated with the chelator 1,4,7-triazacyclononane-1,4,7-triacetic acid (NOTA) *via* lysine side chain (NOTA-CHP) and either the Cy5- or the sCy7.5-NHS ester was reacted with the N-terminal amine, as described above. To prepare a single injection dose, 10 nmol (from stock solution of 2 µM) of CHP was diluted in 0.1 M ammonium acetate along with 18.5 MBq [^64^Cu]CuCl_2_ to a final volume of 0.1 mL. The solution was agitated at 70 °C for 1 hr, followed by radio-HPLC, which confirmed the radiolabeling and allowed for purification of the radiolabeled CHP.

Radio-HPLC was performed on a Waters system using an ArcAcquity HPLC system using the following solvents and solvent gradients: solvent A = 0.1% TFA in water, solvent B = 0.1% TFA in acetonitrile; solvent gradient of 95% A and 5% B during 0-5 min elution time, 95-20% A and 5-80% B during 5-20 min elution time; 100% B during 20-21 min elution time; 95% A and 5% B during 21-25 min elution time. UV-vis absorption at 254 nm and radioactivity as measured by sodium iodide detector were monitored during the HPLC. Prior to injection, the dose was sterile-filtered.

### Positron Emission Tomography/Magnetic Resonance (PET/MR) Imaging

NU/J mice (5 to 6 weeks old, n = 3 per group) were tail vein injected with ^64^Cu-labeled CHPs (0.5 mCi ^64^Cu/10 nmol CHP) *via* catheter under anesthesia (sevoflurane 1.5-2.5%). All PET/MR imaging studies were performed under continuous, consistent anesthesia, using the lines built into the nanoScan PET/MRI instrument (Mediso, Budapest, Hungary). Heated air exchangers were used to maintain chamber temperature and a pressure sensor was used to monitor animal respiration rates during the imaging procedures. MRI acquisition included both multiFOV 3D GRE and Fast Spin Echo T2 sequences.

Images were taken at 2, 4, 6, 24, and 48 hr post-injection (p.i.) and analyzed with VivoQuant 2022 software (inviCRO, Boston, MA). Intensities were normalized at 0.3 AU (T1), 10 AU (T2), and 10 SUV (PET) with a minimum of 0 for each modality. SUV_max_ was determined using 12 pixel 3-D ROIs placed on areas with maximum intensity.

### Statistical Analysis

Data are reported as mean ± standard deviation (SD). Statistical analyses were performed using Excel Version 2510 and OriginPro Version 2025 SR1. Normality was tested using Shapiro-Wilk tests. Unpaired Student’s t-tests were used to compare differences between two groups of equal sample size. One- or two-way ANOVA with Tukey post-hoc test were used to compare multiple groups.

## Results

### NIRF-conjugation has minor effect on triple helical folding of CHPs

CHPs incorporating (2S, 4S)-4-fluoroproline (f) in the X-position of GXY repeats were previously demonstrated to bind to denatured collagen without heat activation because fluoroprolines destabilize homotrimeric triple helix formation (*T_m_* near or below 37 °C) [9]. This CHP sequence has been utilized for targeting denatured collagen in models of cancer [9, 10], fibrosis [17], and other disorders [36, 37]. In this study, we investigated CHPs based on (GfO)_9_, which were further conjugated at the N-termini with NIRF dyes (Cy5 or sCy7.5), using an aminohexanoic acid (Ahx) spacer (Fig. 1). As expected, NIRF-conjugated targeted (GfO)_9_ CHPs (^TARG^CHP) showed clear CD melting curves with characteristic sigmoidal shapes, while no melting was observed for scrambled CHPs (^SCR^CHP, Fig. 2A). Cy5- and sCy7.5-^TARG^CHPs melted at 35.2 ± 0.6 °C and 30.6 ± 0.9 °C, respectively (Fig. 2A). Compared to unlabeled (GfO)_9_, the *T_m_* of Cy5-^TARG^CHP was 6 °C higher [9], which can be explained by hydrophobic interactions between dye molecules facilitating homotrimer formation similar to CHPs conjugated with carboxyfluoresceine (CF). In contrast, the *T_m_* of sCy7.5-^TARG^CHP was similar to the unlabeled CHP, despite the extended hydrophobic surface of sCy7.5, likely because electrostatic repulsion between its negatively-charged sulfonate groups suppresses dye-dye association. According to HPLC analysis, Cy5-CHP was more hydrophobic than sCy7.5-CHP.

**Fig. 2.**
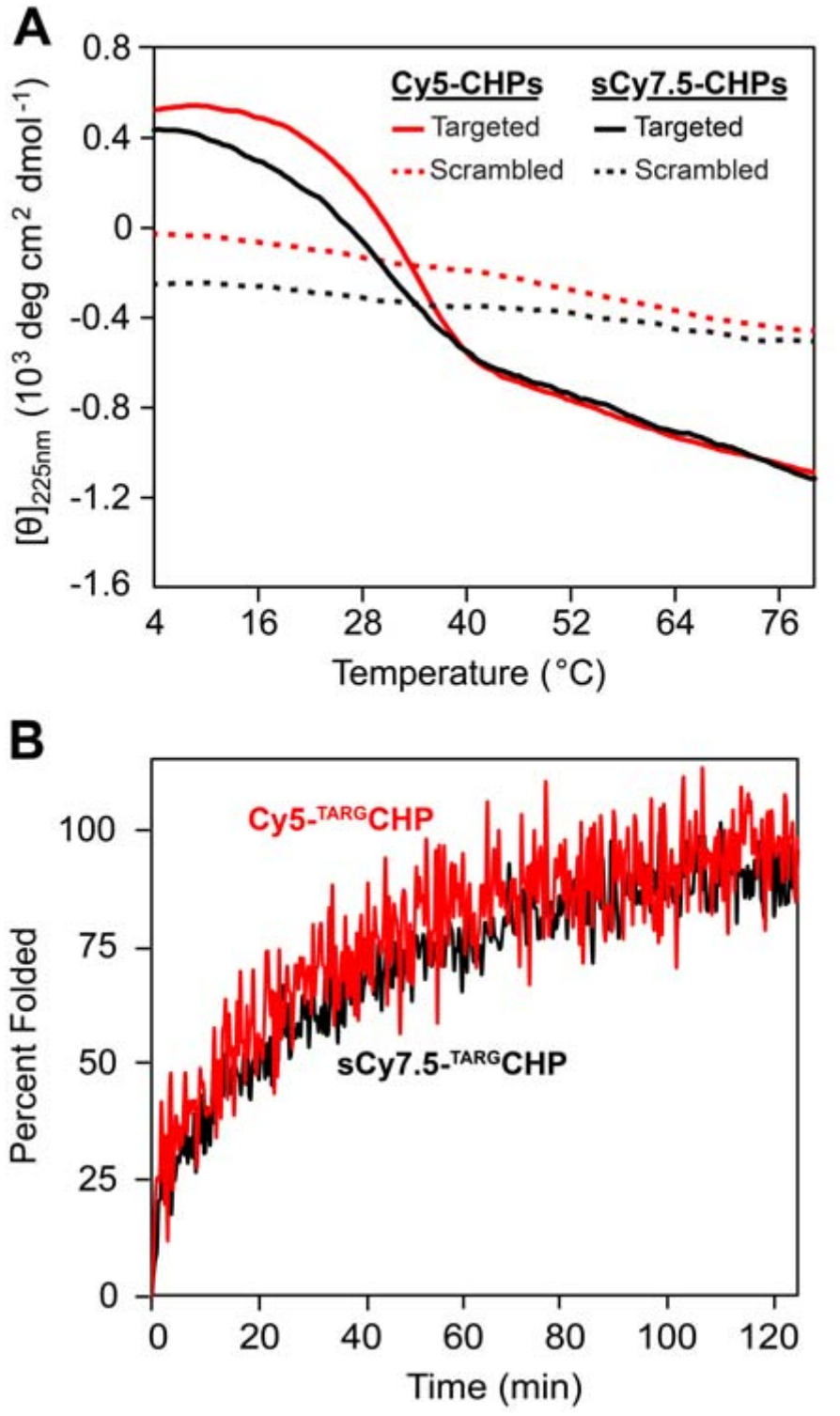
CD characterization of targeted (solid lines) and scrambled (dotted lines) NIRF-CHPs (150 µM, n = 3 per CHP). **(A)** Targeted Cy5- and sCy7.5-CHPs showed thermal melting temperatures at 35.2 ± 0.6 °C and 30.6 ± 0.9 °C, respectively. Unlabeled (GfO)_9_ CHPs melt at 29 °C [9]. **(B)** Refolding curves for the NIRF-CHPs with targeted sequence recorded at 4 °C.

The NIRF dyes had minimal effect on refolding kinetics of the CHPs. The Cy5- and sCy7.5-^TARG^CHPs exhibited refolding rates similar to unmodified CHPs (at 150 µM) [9], with 50% of CHPs forming homotrimers in 13.7 ± 3.1 min and 11.8 ± 2.9 min, respectively (Fig. 2B). These data demonstrate that N-terminal NIRF dyes have minor effects on CHP triple helical stability and refolding kinetics.

### sCy7.5 but not Cy5 causes CHP to nonspecifically bind denatured collagen

To further understand the characteristics of NIRF-CHPs, we investigated their affinities for denatured collagen (Fig. 3). Cy5-^TARG^CHPs exhibited specific binding to denatured collagen compared to the scrambled control and free dye. sCy7.5-^TARG^CHPs, however, showed reduced specificity for denatured collagen: both the scrambled CHP and the free dye exhibited significant binding, although the binding was still statistically higher for the targeted CHP compared to scrambled CHPs.

**Fig. 3.**
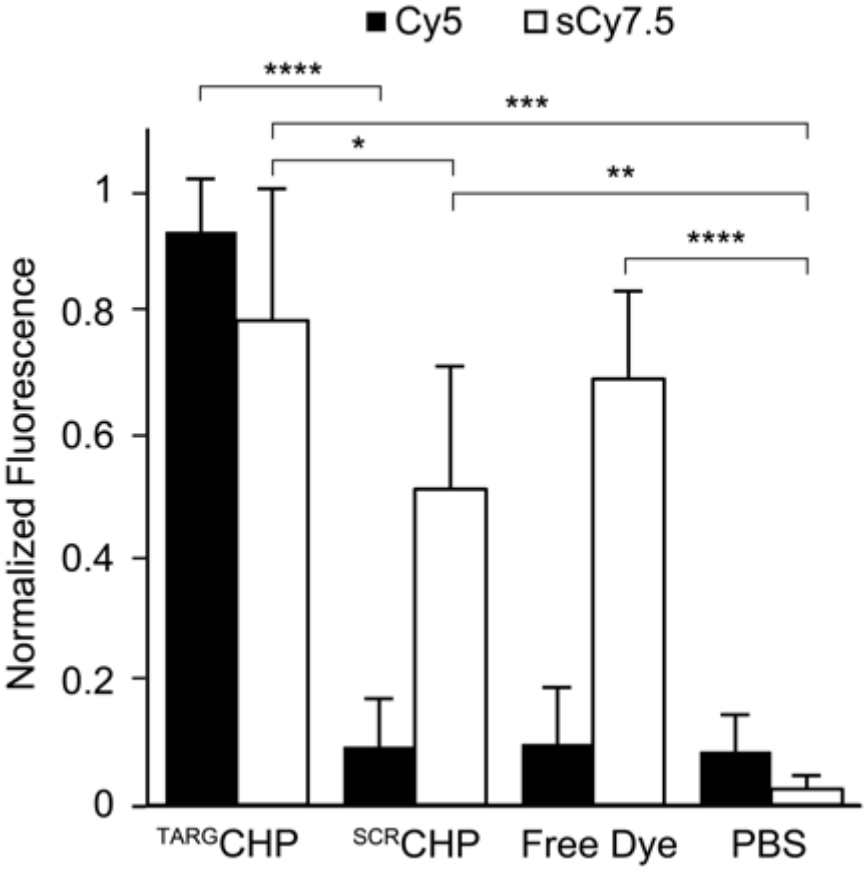
Binding of NIRF-CHPs and free dyes to thin gelatin (denatured collagen) films after overnight incubation at 4 °C (n = 9 per compound). Significance was determined using single-factor, one-way ANOVA with Tukey post-hoc test (*p<0.01, **p<10^-5^, ***p<10^-6^, ****p<10^-10^).

### sCy7.5 dye itself mediates nonspecific binding to serum albumin in vitro

Previous studies using CHPs conjugated with NIRF dyes demonstrated high serum stability [22] and relatively slow clearance time in mice (6 hr to 7 days), depending on the dye used [6, 9–11, 16, 17, 21]. In contrast, recent reports of CHPs designed for nuclear imaging, which lack NIRF dyes, showed clearance in less than 2 hr p.i. [14, 15]. Prior work has shown that cyanine dyes can bind to hydrophobic subdomains IIA and IIIA of albumins [38–40]. Thus, we hypothesized that the observed differences in clearance times following i.v. injection were due to nonspecific binding between NIRF dye and serum proteins, allowing the CHPs to escape renal clearance and remain in circulation for extended periods of time.

Using BSA as a model serum protein, we utilized quenching of intrinsic tryptophan fluorescence from BSA to study the NIRF binding [41–43]. This method assumes that ligand binding to BSA is 1:1, allowing for estimation of the association constant (k_a_) from the slope of the linear best-fit line [26]. Additionally, measuring change in BSA’s tryptophan fluorescence provides consistency across different dyes that have disparate maximum excitation/emission wavelength pairs. The linear titration curves for Cy5 and sCy7.5 dyes and CHPs (targeted and scrambled) are shown in Fig. 4, with k_a_ values reported in Table 1.

**Fig. 4.**
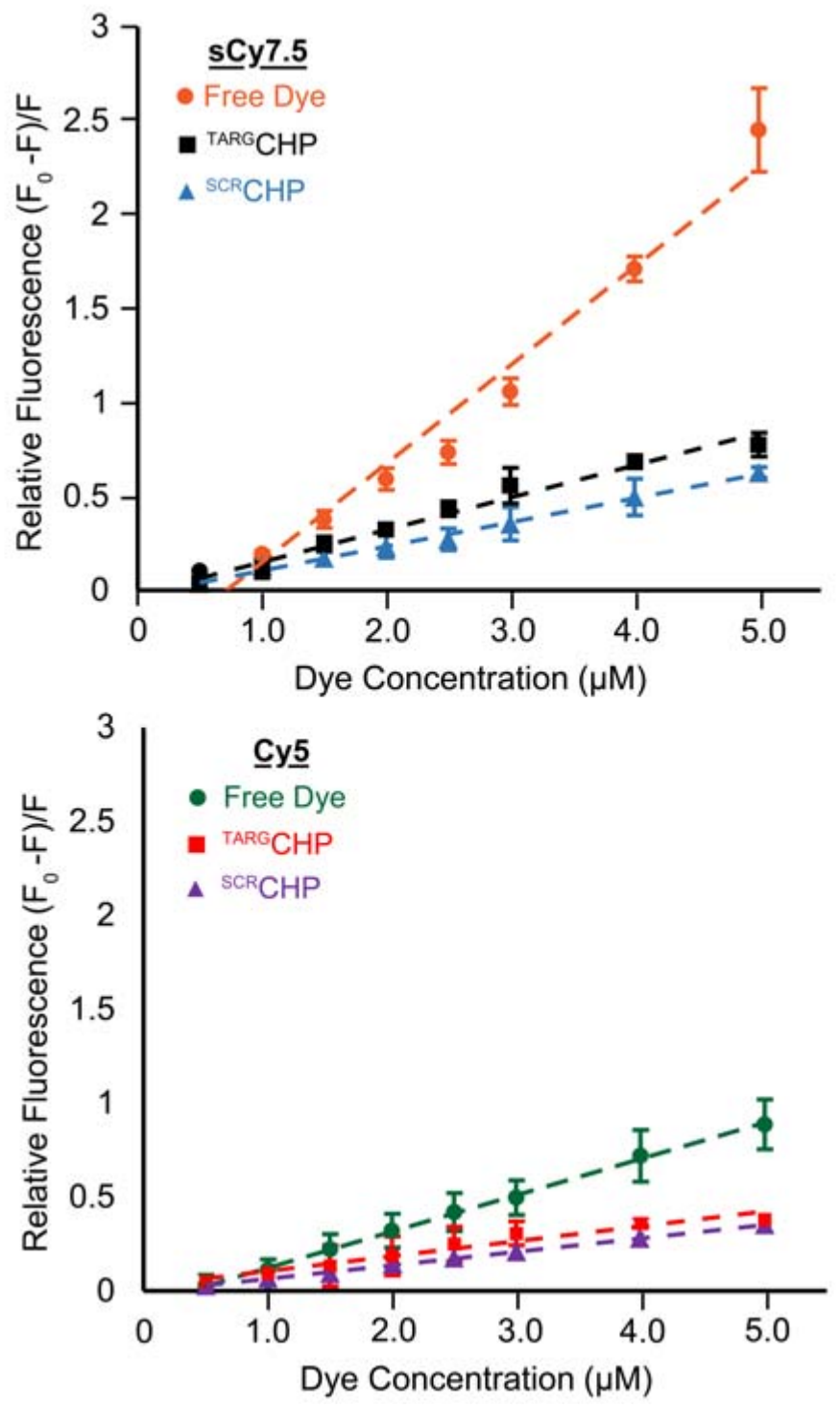
Binding of NIRF-CHPs and free dyes to BSA, measured by quenching of intrinsic tryptophan fluorescence. Relative fluorescence (Ex/Em 279/345 nm) was plotted as a function of NIRF dye concentration (0 – 5.0 μM), with BSA concentration remaining constant at 2.0 μM. Association constants (k_a_ in Table 1) were determined from the slope of the plot (dashed lines, n = 3 per concentration and compound).

**Table 1.**
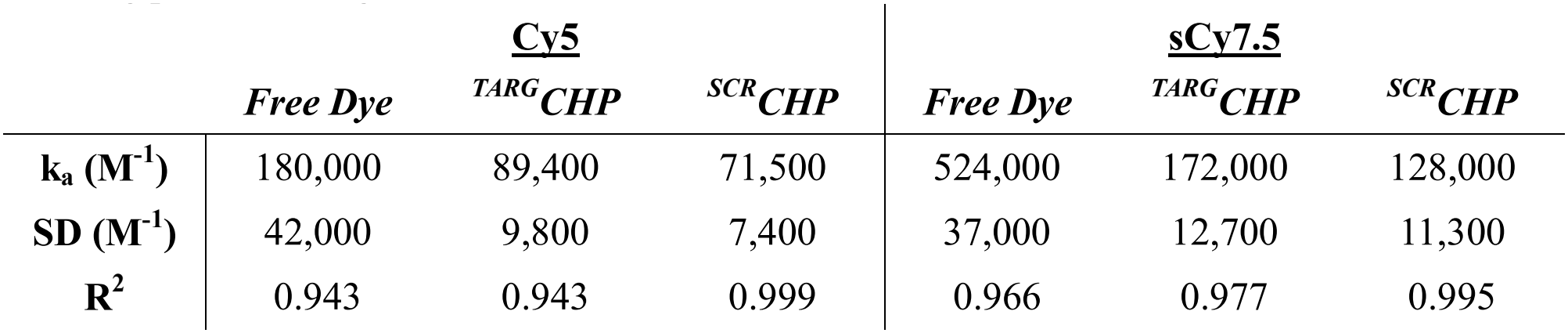
BSA association constants (k_a_) for NIRF dyes and NIRF-CHPs determined from BSA binding plots from Figure 4.

The results show that sCy7.5 has a greater affinity for BSA than Cy5 (Fig. 5), with the sCy7.5 conjugates’ k_a_ values 1.8 to 2.9 times greater than their Cy5 counterparts (Table 1). Dyes themselves showed overall higher affinity than CHP conjugates, likely due to the hydrophilic nature of the CHPs. Since Cy5 is considered more hydrophobic than sCy7.5, the difference in BSA affinity appears to originate from the large naphtho-fused aromatic groups of sCy7.5 (Fig. 4), as previously reported [26].

**Fig. 5.**
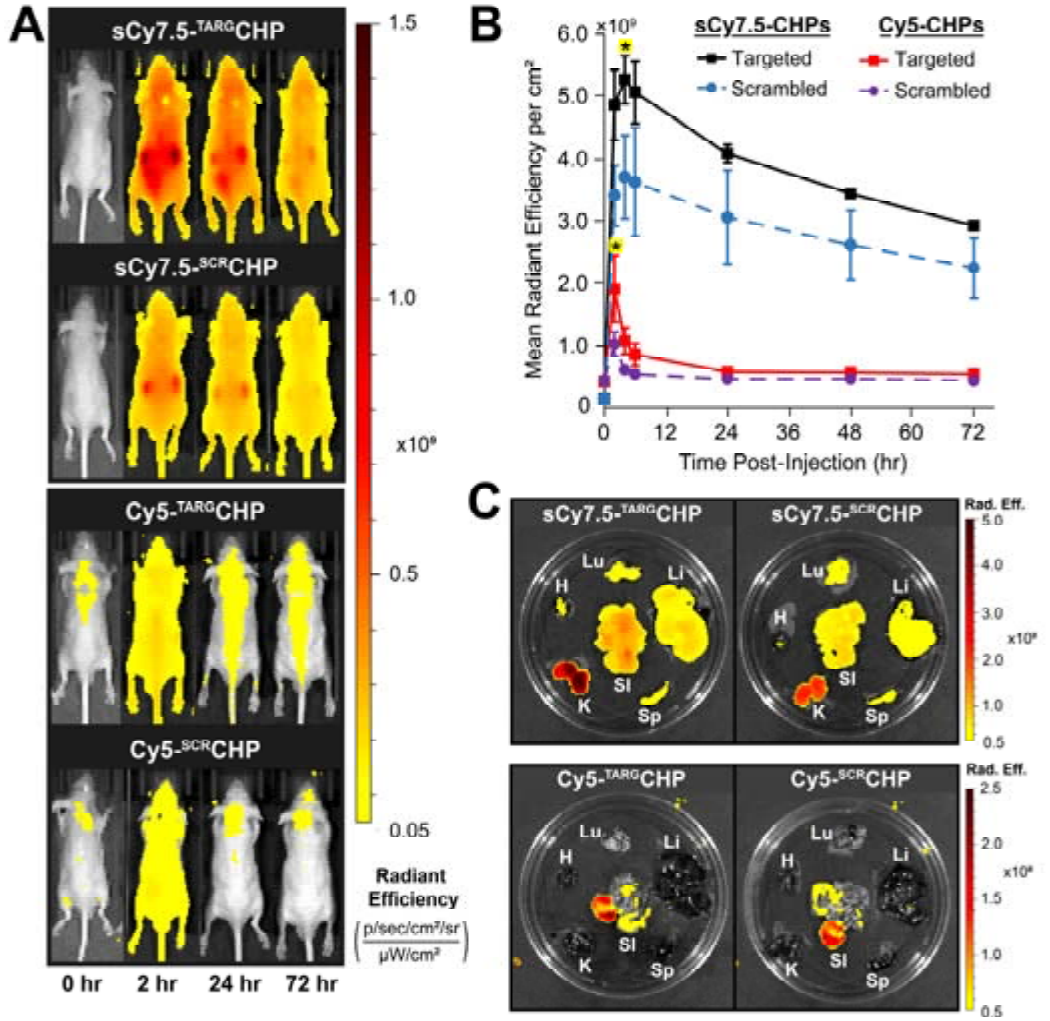
Fluorescence imaging of healthy NU/J mice after i.v. injection of NIRF-CHPs. **(A)** Representative whole-body NIRF images at *t* = 0 (pre-injection), 2, 24, and 72 hr p.i. of mice injected with sCy7.5- or Cy5-labeled targeted (^TARG^CHP) or scrambled (^SCR^CHP) CHPs. **(B)** Quantification of radiant efficiency over 72 hr (n = 3 per group). Highlighted asterisks indicate significant differences between ^TARG^CHP and ^SCR^CHP determined by one-way ANOVA with Tukey post-hoc test. Fluorescence from Cy5-conjugated CHPs (both targeted and scrambled CHP) cleared within 6 hr, while fluorescence was still detectable 72 hr p.i. for sCy7.5-conjugated CHPs. **(C)** Representative fluorescence images of lung (Lu), liver (Li), spleen (Sp), stomach and intestines (SI), kidneys (K), and heart (H) harvested at 72 hr p.i. sCy7.5-CHP signal was detectable in all tissues harvested, whereas only autofluorescence signal from food in the stomach was detected in Cy5-CHP-injected mice.

To further confirm this, we tested Cy5.5 (Fig. S1), which has a similar backbone structure to Cy5 but with the large naphthyl group comparable to sCy7.5. Prior studies have shown that CHPs conjugated with Cy5.5 were detectable at tumors 6 to 7 days p.i. [10, 11], suggesting a long circulation time in mice after i.v. injection. Cy5.5’s k_a_ for BSA was 446,000 M^-1^, which was more than twice that of Cy5 and close to sCy7.5 (Fig. S2, Table 1). The results suggest that the naphthyl groups of both the sCy7.5 and Cy5.5 conferred affinity for BSA, which may have led to their prolonged circulation and tumor retention *in vivo*.

### sCy7.5-mediated nonspecific binding to serum proteins prolongs CHP circulation *in vivo*

Healthy NU/J mice (5 to 6 weeks old) were used to compare *in vivo* clearance of the two NIRF-CHPs. Mice (n = 3 per CHP) were injected with 2 nmol Cy5 or sCy7.5-labeled CHPs (targeted or scrambled) *via* the tail vein. Whole-body NIRF imaging was performed at *t* = 0, 2, 4, 6, 24, 48, and 72 hr post-injection (p.i.). Representative NIRF images from each CHP group are shown in Fig. 5A. Radiant efficiency was quantified from equal-sized regions of interest (ROIs) within the image for each CHP group (Fig. 5B). Organs were harvested from one mouse from each CHP group for ex vivo imaging (Fig. 5C).

Whole-body NIRF imaging of healthy mice demonstrated that sCy7.5-CHPs had long circulation time and were detectable even 72 hr p.i., whereas Cy5-CHPs cleared within 6 hr p.i. (Fig. 5A, 5B). High signal intensity was observed in the kidneys of mice injected with sCy7.5-CHPs over the duration of the experiment and in *ex vivo* organs (Fig. 5A, 5C), suggesting renal clearance as the primary elimination pathway for NIRF-CHPs. Cy5-^TARG^CHPs showed significantly higher signal than scrambled control peptides at 2 hr p.i. and the same was true for sCy7.5-^TARG^CHPs at 4 hr p.i. In *ex vivo* imaging of harvested organs (collected after 72 hr p.i.), sCy7.5-CHP signal was observed in all tissues harvested; however, for Cy5-CHPs, there was only autofluorescence signal from the stomach and intestines due to diet (Fig. 6C). Signal in the heart of sCy7.5-CHP-injected mice suggested that the peptides were still in circulation even at 72 hr p.i.

**Fig. 6.**
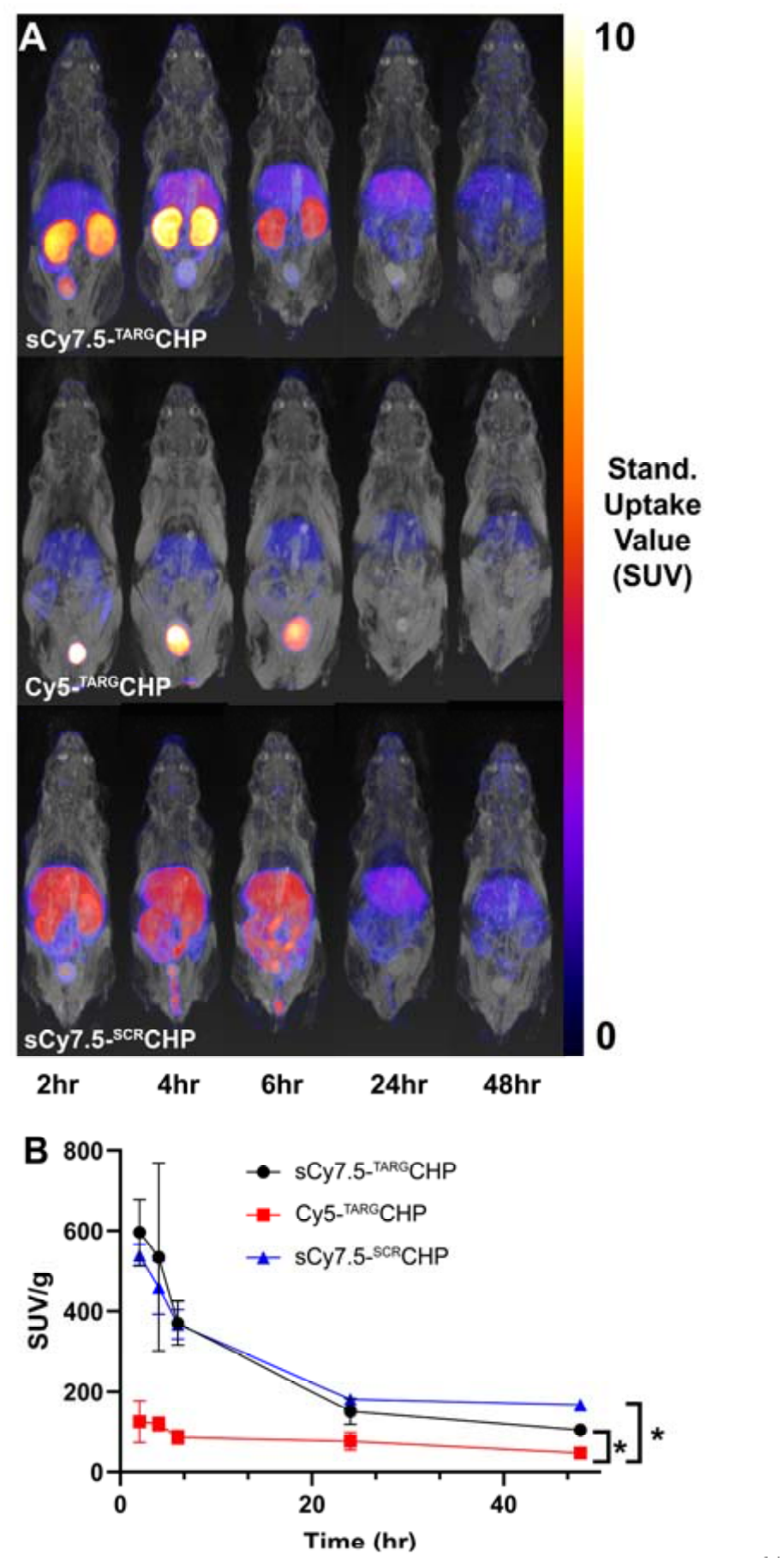
PET/MR imaging of healthy NU/J mice after i.v. injection of ^64^Cu-loaded NIRF-CHPs. **(A)** Representative whole-body PET/MR images at 2, 4, 6, 24, and 48 hr p.i. of mice injected with sCy7.5-CHPs (targeted or scrambled) or Cy5-^TARG^CHP (n = 3 per group), further conjuaged with NOTA, and loaded with ^64^Cu. **(B)** Quantification of standard uptake value (SUV) per gram (g) over 48 h. Asterisks indicate significant differences (p<0.05) between sCy7.5- and Cy5-CHPs, as determined by unpaired t-tests and two-way ANOVA. SUV/g for both sCy7.5-CHPs was significantly greater than Cy5-^TARG^CHP and still detectable at 48 hr p.i.

Blood was collected *ex vivo* from the hearts of one mouse from each CHP group and CHP content was analyzed using calibration curves produced using blank serum spiked with CHPs (Fig. S3). Targeted and scrambled sCy7.5-CHPs were detected in serum samples at 0.37 ± 0.08 µM and 0.45 ± 0.04 µM, respectively. Targeted and scrambled Cy5-CHPs, in contrast, were nearly absent from the blood at 0.02 ± 0.01 µM and 0.04 ± 0.04 µM, respectively. Overall, these data suggest that sCy7.5 dye mediates binding of dye-labeled CHPs to serum proteins thereby prolonging their circulation time *in vivo*.

### Extended circulation sCy7.5-CHPs observed in positron emission tomography/magnetic resonance (PET/MR) imaging

Direct comparison between probes labeled with different dyes is limited by their distinct spectral properties. The longer polymethine chain and naphtho-fused end groups of sCy7.5 shift its excitation and emission wavelengths over 100 nm further into the near-infrared range than Cy5, which reduces tissue absorption and scattering *in vivo*. Consistent with this, we observed higher signal to background ratio for sCy7.5-CHPs than Cy5-CHPs during NIRF imaging, most likely because of absorption by tissue components, such as hemoglobin [44]. In addition, proteolytic degradation of the peptide before clearance could release dye-bearing fragments, which may contribute to the observed signal.

To compare the probes independently of their optical properties, we therefore radiolabeled the NIRF-CHPs and tracked them by positron emission tomography/magnetic resonance (PET/MR) imaging. PET/MR imaging is also more clinically translatable than fluorescence imaging, which is limited by tissue penetration depth, making it a more relevant modality for developing CHPs as theranostic agents. The NIRF-CHPs were further conjugated with the chelator 1,4,7-triazacyclononane-1,4,7-triacetic acid (NOTA) and radiolabeled with ^64^Cu at a radiochemical yield >95% and an average apparent molar activity of 1.85 ± 0.6 GBq/µmol (Fig. S4).

Similar to the NIRF study, mice were imaged with PET/MR at 2, 4, 6, 24, and 48 hr p.i. Static PET scans showed typical organ uptake for a small peptide with clearance proceeding renally, as evidenced by high SUV in the kidneys and bladder (Fig. 6A). Both targeted and scrambled sCy7.5-CHPs demonstrated prolonged clearance in mice, whereas the Cy5-^TARG^CHPs cleared much faster (Fig. 6B). The PET half-life of the sCy7.5-CHPs appeared shorter than in NIRF imaging, which could be caused by the ^64^Cu-NOTA complex reducing affinity for serum proteins and leading to relatively faster clearance.

### sCy7.5-conjugated CHPs exhibited nonspecific binding to vertebral column in zebrafish osteogenesis imperfecta model

We recently reported that Cy5-^TARG^CHPs specifically detect denatured collagens in mutant *Chihuahau* (*Chi/+*), a zebrafish model for dominant osteogenesis imperfecta (OI) [45]. When we performed a comparative NIRF imaging study in zebrafish using the two NIRF-CHPs, only Cy5-CHPs showed targeted binding to mutant vertevbrae at 24 hr p.i., while sCy7.5-CHPs showed no difference between targeted and scrambled sequences (Fig. 7). Additionally, *ex vivo* NIRF imaging showed sCy7.5-CHP signal in *Chi/+* vertebral columns at 72 hr p.i. (data not shown). These results suggest that the prolonged circulation and nonspecific uptake of sCy7.5-CHPs obscured the specific, triple helix-mediated binding of the probe denatured collagen.

**Fig. 7.**
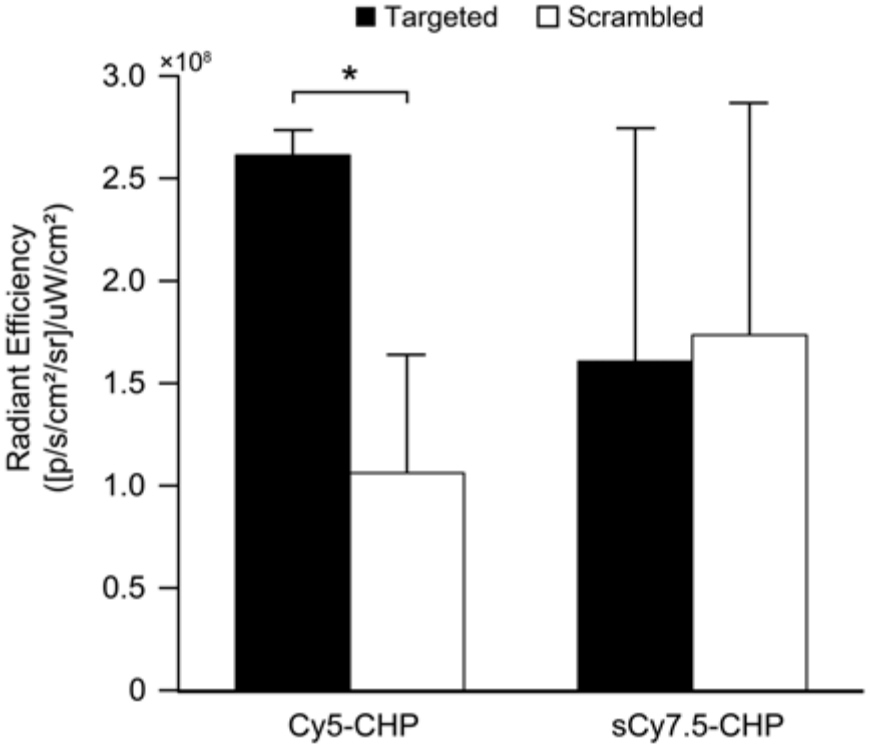
*Ex vivo* NIRF signal in vertebrae of *Chi/+* zebrafish 24 hr after intraperitoneal injection of targeted or scrambled Cy5- and sCy7.5-labeled CHPs (n = 3 per group). Significance determined by unpaired t-test (* p < 0.05).

## Discussion

To date, NIRF-CHPs for *in vivo* imaging have been prepared with a wide variety of cyanine dyes from different vendors, conjugated to either the GPO or GfO sequence. Early iterations used the GPO sequence conjugated to IR680RD [9, 12, 13, 21, 22, 46] or IR800CW [6, 22]. These were later largely replaced by probes with the GfO sequence, which can bind collagen *in vivo* without heat-activation, and labeled with Cy5, Cy7, or their derivatives that are more widely available [9–11, 16, 17, 36, 37, 47]. Because CHPs based on GPO or GfO repeats have different binding affinities for denatured collagen and variation in dye structure can strongly influence *in vivo* imaging, our study focused on *in vivo* behavior of NIRF-CHPs with GfO-based sequences and dye analogs of Cy5 and Cy7, including those with benzo-fused (designated as CyX, where X = 5 or 7, representing the number of methine carbons between heterocycles) or naphtho-fused rings (designated as CyX**.5**), and their sulfonated forms [**s**CyX(.5)].

GfO-based CHPs conjugated to (s)Cy5 or sCy7 dyes, which have benzo-fused rings, were used to detect ECM remodeling *in vivo* in mouse models of intervertebral disc (IVD) degeneration [47], lung fibrosis [17] and rheumatoid arthritis (RA) [37], as well as a zebrafish model of osteogenesis imperfecta (OI) [36]. In the IVD degeneration model, *in vivo* fluorescence imaging showed significant differences between targeted and scrambled CHPs 3 hr after i.v. injection. Similarly, in the bleomycin lung fibrosis model, CHP targeting was observed *ex vivo* 4 hr after i.v. injection. In studies using GfO-based CHPs, *in vivo* NIRF imaging was performed within 4 hrs following intravenous injection because of short circulation time. These results demonstrated that conjugation of sCy5 to CHPs led to similar circulation times as Cy5-CHPs, where *in vivo* NIRF signal peaked at 2 hr p.i. and returned to baseline levels by 6 hr p.i. in WT mice. In the collagen antibody-induced model of RA, CHP targeting was observed in joints 2 hr after i.v. injection and the signal cleared within 24 hr. The results show that cyanine dyes with benzo-fused aromatic rings, irrespective of sulfonation, mainly clears *via* the renal pathway, giving circulation times and window of *in vivo* detection between 1 to 4 hr p.i. For the zebrafish study conducted by our research team [36], Cy5-CHPs were injected intraperitoneally, and we only performed NIRF imaging of excised tissue at 24 and 72 hr p.i. Here, specific targeting of denatured collagen was observed at 24 hr p.i. (Fig. 7), but by 72 hr p.i., signals returned to background level (data not shown). Direct comparison between mouse and zebrafish studies is difficult because the two models differ in physiology and metabolic rate, as well as in how CHP was administered (intravenous for mice, intraperitoneal for zebrafish). Even so, Cy5-CHP cleared from zebrafish within 1 to 3 days. That is slower than mice but much faster than Cy5.5- and sCy7.5-CHP, which were still detectable in mice 5 days after injection (see below).

Our research group used Cy5.5-CHP to target denatured collagen in breast and osteosarcoma mouse models [10, 11], and Linder et al. used sCy7.5-CHPs to detect denatured collagens associated with subretinal fibrosis in both laser-induced and transgenic mouse models [16]. Both probes have dyes with large naphtho-fused rings (CyX.**5**), which we identified in this study as a moiety driving binding to albumin and other serum proteins leading to increased circulation time. Strong NIRF signals from Cy5.5-CHPs were detected in orthotopic tumors with approximately 60 hr half-life. Although we did not directly test the *in vivo* behavior of Cy5.5-CHPs, our albumin binding assay showed its BSA affinity to be similar to that of sCy7.5-CHP, which is more than twice that of Cy5-CHP (Fig. S2, Table 1). In the subretinal fibrosis study, a significant difference between scrambled and targeted sCy7.5-CHP signal was observed five days after 1 nmol i.v. injection, suggesting prolonged circulation time that enabled long residence time at target tissues. Results from these studies suggest that, when conjugated to CHPs, both Cy5.5 and sCy7.5 cause nonspecific binding of their naphtho-fused aromatic rings to serum proteins, thereby delaying renal clearance and increasing circulation time. Hydrophobic and aromatic moieties are known to possess affinity for serum proteins [26–30, 34], particularly subdomains IIA and IIIA of albumins [38–40], which was previously exploited to increase the half-life of small molecule and peptide drugs [31–33, 35]. In zebrafish, sCy7.5-CHP showed no difference between targeted and scrambled sequences at either 24 hr (Fig. 7) or 72 hr (data not shown) p.i. This suggests that the non-specific binding of sCy7.5 also masked CHP hybridization to denatured collagen in the bones of OI zebrafish. Imaging beyond 72 hr p.i. may reveal specific targeting, as nonspecific signal clears, while hybridized CHP is retained.

Recent reports of new CHP-based probes [10, 11, 16, 17, 36, 37, 47], together with results presented here, suggest that dye selection matters more than previously appreciated, and that the best choice depends on the intended application. Diagnostic imaging requires a high target-to-background ratio, therefore unbound probe should clear quickly from circulation [48, 49]. (s)Cy5- and (s)Cy7-conjugated CHPs are therefore better-suited to diagnostics since they achieve a high signal-to-noise ratio within a few hours after injection. Drug delivery has the opposite requirement: prolonged exposure to the target tissue, with minimal off-target effects. To that end, (s)Cy5.5- and (s)Cy7.5-labeled CHPs are more appealing as carriers, because their long circulation time allows the CHP to find sites of ECM remodeling and supports sustained retention at target tissues. The nonspecific binding observed with sCy7.5 in zebrafish remains a concern for this application since accumulation at non-target sites would lower efficiency and raise the risk of side effects.

Our findings that NIRF dye conjugation can modulate the albumin-binding affinity and *in vivo* half-life of CHPs suggests that CHPs could similarly be modified with fatty acids to prolong circulation, as exemplified by the lipidated GLP-1 analogs semaglutide and liraglutide [35]. While GfO-based CHPs themselves are unlikely to possess intrinsic biological activity, small-molecule drugs can be conjugated to CHPs to direct them to sites of active collagen remodeling. For such drug-CHP conjugates and for CHPs engineered to be bioactive, extending circulation time by peptide modification could substantially improve therapeutic efficacy.

## Conclusion

Here, we investigated how conjugation of a near-infrared fluorescent dye (Cy5 or sCy7.5) affects the collagen-binding behavior and *in vivo* circulation of CHPs with GfO sequence. Both NIRF-labeled CHPs showed melting temperatures and refolding kinetics comparable to those of unlabeled CHP, indicating that dye conjugation does not interfere with triple helix formation. sCy7.5-CHPs, which have naphtho-fused aromatic rings, however, exhibited intrinsic affinity for both denatured collagen and BSA, and this nonspecific binding was retained upon conjugation to CHPs. Cy5-CHPs, which have benzo-fused aromatic rings, in contrast, bound denatured collagen specifically and showed low affinity for BSA. Following intravenous injection in WT mice, sCy7.5-CHPs remained detectable at 72 hr p.i. by NIRF imaging and 48 hr p.i. by PET/MR imaging *via* detection of ^64^Cu, whereas Cy5-CHPs were cleared within 6 hr p.i. by both modalities. In zebrafish, Cy5-CHPs detected remodeling collagen in the vertebral column of the osteogenesis imperfecta mutant, while sCy7.5-CHPs did not, owing to high background binding. Although prior work showed that CHPs conjugated with NIRF dyes with naphtho-fused aromatic rings, such as Cy5.5 and sCy7.5, promote extended circulation time but can target denatured collagen associated with pathology (e.g., cancer and fibrosis), our work demonstrated that prolonged circulation and target specificity trade off against one another in a dye-dependent manner, underscoring the need to consider dye chemistry in the design of CHPs for diagnostic and therapeutic applications.

## Supporting information

SI-NIRF-CHP

## Acknowledgements

This work was supported by NIH R01AR084689 (SMY), and in part by funding obtained by AF from the Italian Ministry of Education, University and Research (MIUR), Regione Lombardia, and the Italian PRIN 2022 M4C2, Investimento 1.1. Near-infrared fluorescence imaging was performed using the IVIS system at the University of Utah Preclinical Cancer Models shared resources core.

## Data availability statement

All data are included in the manuscript and supplementary file. Additional data are available upon request from the corresponding author.

## Ethics approval and consent to participate

All animal experiments were conducted in accordance with the protocols approved by the Institutional Animal Care and Use Committee (IACUC) at the University of Utah (Approval No. 2388) and Organismo preposto al benessere degli animali (OPBA) of the University of Pavia (Approval No. 260/2020-PR).

