## Supplementary material for "Cyanine Dye Structure Governs In Vivo Circulation and Collagen Targeting of Collagen Hybridizing Peptides": SI-NIRF-CHP

**Supporting Information**

**Ex Vivo Serum Analysis**

To determine whether CHPs were present in ex vivo serum samples, calibration curves were generated for Cy5- and sCy7.5-CHPs spiked in blank serum (Invitrogen) and diluted with PBS over the concentration range 0.1 – 1 µM CHP. For each concentration, 50 µL was added to n = 3 wells and imaged using the IVIS Spectrum imager. Radiant efficiency for each well was quantified and reported as mean ± SD per concentration. The experiment was performed at 37 °C and in triplicate. Linear best-fit lines were applied to the combined data to produce calibration curves for Cy5- and sCy7.5-CHPs.

Ex vivo serum samples were thawed to room temperature and diluted 10× with PBS. To n = 3 wells, 50 µL of diluted serum was added and imaged with the IVIS imager. Radiant efficiency was quantified for each well and the corresponding calibration curve (Fig. S3) was used to determine CHP concentration. Values are reported as mean concentration ± SD.

**^64^Cu Production**

^64^Cu was produced, on average, at 72.5 MBq/µA-hr with the specific activity ranging from 4.2 – 8.5 GBq/µg Cu. Radionuclidic purity was assayed on HPGe to be 99.3% at EOB and >99.9% after 24 hours (at start of radiolabeling), when short-lived copper isotopes had decayed. No non-copper isotopes were observed in the product via HPGe. pH was neutralized with 1 M ammonium acetate and confirmed before radiolabeling.

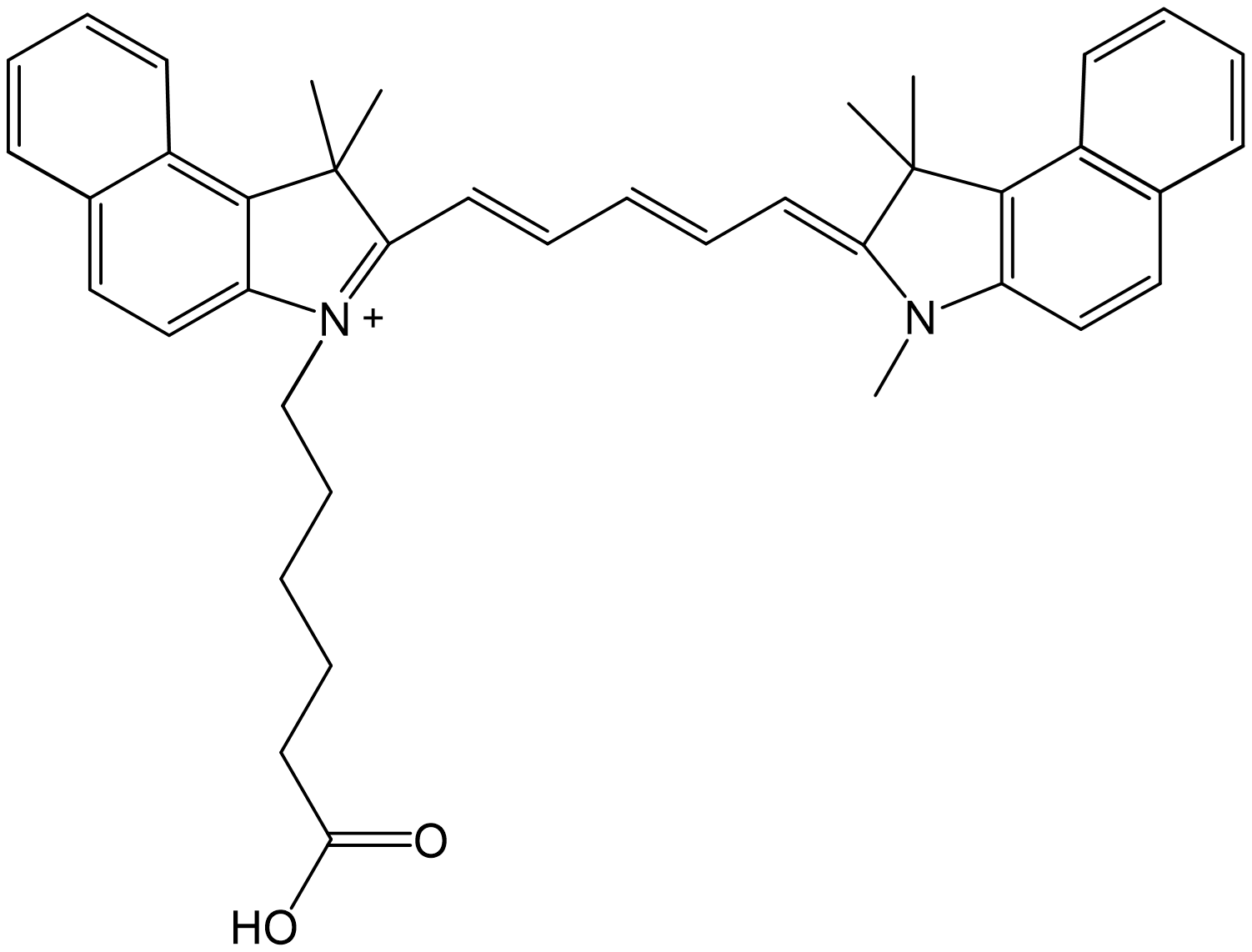

**Fig. S1.** Chemical structure of Cyanine5.5 (Cy5.5).

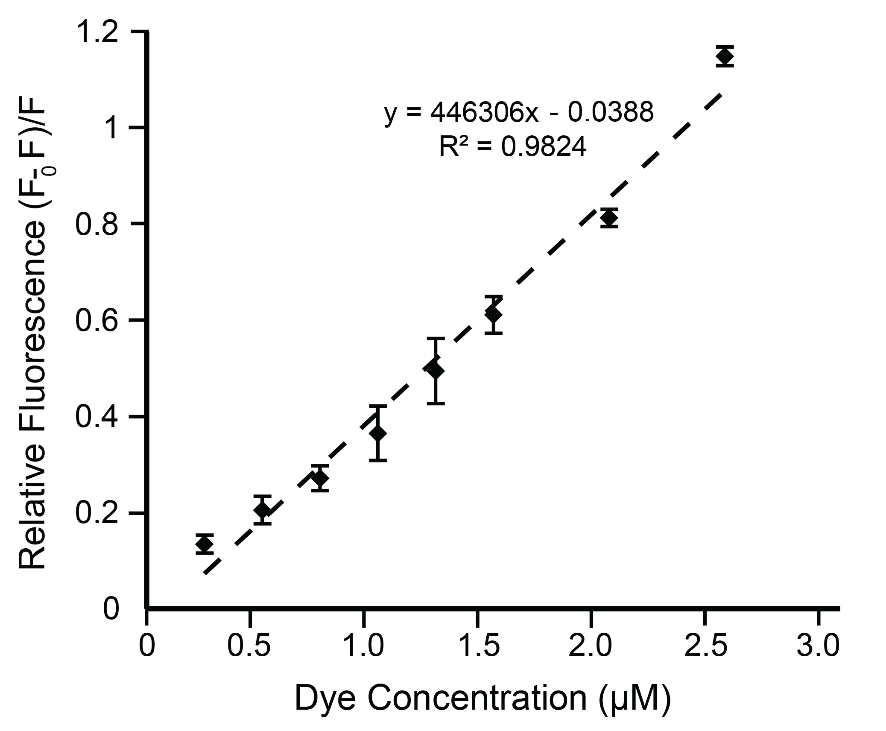

**Fig. S2.** BSA binding assay performed with Cy5.5 dye ([BSA] = 2.0 µM; [Cy5.5] = 0-2.5 µM). Assay performed in triplicate.

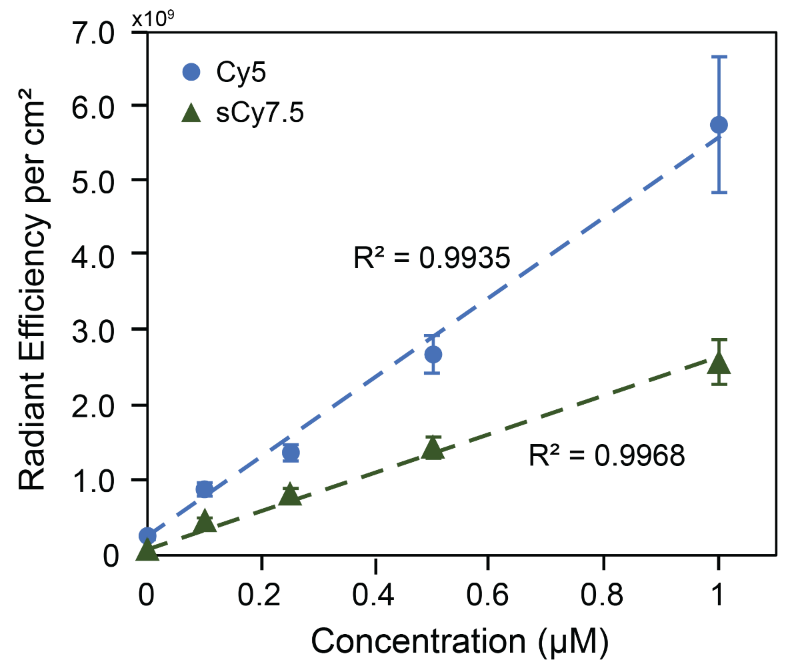

**Fig. S3.** Calibration curves obtained for NIRF-CHPs spiked in mouse serum and diluted by 10× with PBS.

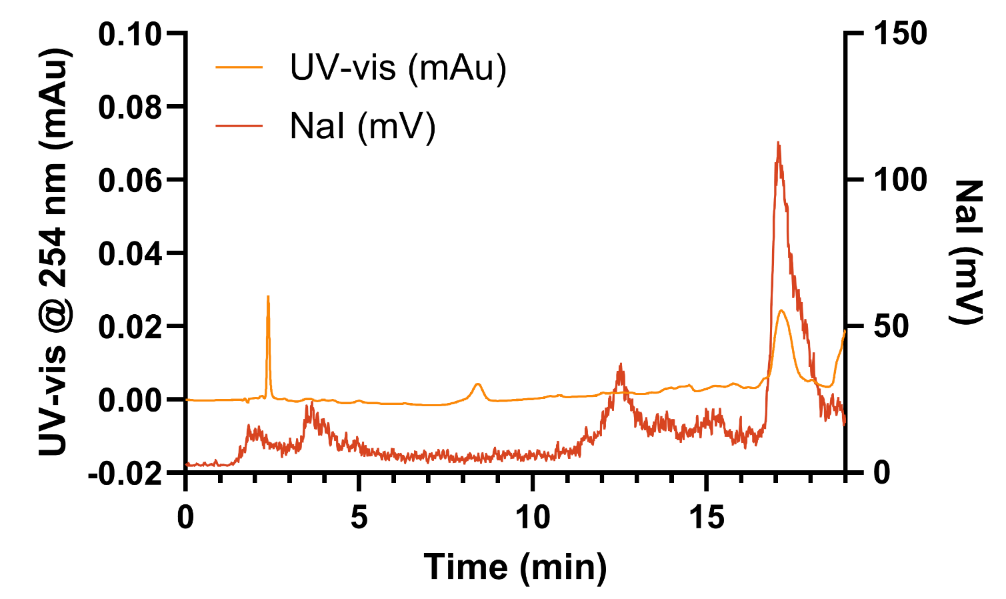

**Fig. S5.** Example radioHPLC trace showing >95% radiochemical yield. The radiolabeled compound has a retention time of 17 minutes, while unlabeled copper has a retention time of 2 minutes.
